# NSUN2 rewires metabolism to support protein secretion and enhance bioproduction

**DOI:** 10.64898/2026.12.27.776636

**Authors:** Zachary A. Bacigalupa, Xiang Ye, Erin Q. Jennings, Andrew P. Jallouk, W Kimryn Rathmell, Jeffrey C. Rathmell

## Abstract

The production of bioactive materials such as viral vectors and neutralizing antibodies for research and clinical applications has realized an exponential increase in demand. NSUN2 is an RNA methyltransferase that modifies tRNA and mRNA substrates altering their stability, localization, and function. While NSUN2 has been well-characterized to regulate innate immune activity in response to active viral infection, its potential role to augment protein secretion and integrated into bioproduction workflows has not been explored. In the current study, we identified NSUN2 as a novel target to aid bioproduction processes. We demonstrated that CHO cells upregulate NSUN2 in high-performing clones and that overexpressing NSUN2 significantly enhanced pembrolizumab production. Further, overexpressing NSUN2 in HEK293FT cells transcriptomically enriched for genes in the unfolded protein response and protein secretion pathways. Functionally, cells overexpressing NSUN2 generated significantly higher viral titers, improving transduction efficiency and lowering the input requirement. Mechanistically, NSUN2 activity reprogramed metabolism to enable fuel flexibility, resistance to nutrient depletion, and UDP-GlcNAc production. Proteomic analysis of purified viral particles showed a significant enrichment in N-Glycans on particles produced with NSUN2-overexpressing cells. Considering the widespread use of these systems in basic research and production of FDA-approved therapies, overexpressing NSUN2 offers an approach that can optimize producer cells to improve yields, making these tools and therapies more accessible.

## INTRODUCTION

There has been an increase in the demand for biologic therapies, partly due to the clinical success of immunotherapies. Neutralizing antibodies are consistently receiving FDA approvals for new targets and/or use cases, and the field is advancing these systems to carry pharmaceutical cargoes in the antibody-drug conjugate format. To meet the demand, large investments have been made into the operation of dedicated biomanufacturing facilities that can scale production. Many of these facilities also support the research and development of producer systems, such as HEK293 and Chinese hamster ovarian (CHO) cells, optimizing their yields through genetic engineering and/or pharmacologic approaches. For antibody production, CHO cells in which glutamine synthetase (GS) is knocked out is the gold standard system and can produce ∼ 5 g/L yields at commercial scales (1). Despite this achievement, these therapies remain costly and continued efforts are aimed at improving output.

NOP2/Sun RNA methyltransferase 2 (NSUN2) is an RNA methyltransferase that catalyzes the addition of a methyl group onto cytosines at the 5-position (m^5^C). The primary targets of NSUN2-mediated methylation are mRNAs and tRNAs, promoting transcript stability and supporting efficient protein translation (2–4). Through its activity, NSUN2 has a multifaceted role to negatively regulate type I interferon (IFN) signaling. One mechanism works by stabilizing TREX2 mRNA, which proceeds to remove cytosolic DNA and inactivates cGAS-STING (5). Intriguingly, NSUN2 was also reported to contain a glucose-binding domain that supporting its methyltransferase activity (5). Another NSUN2-mediated mechanism to suppress type I IFN signaling occurs through destabilization of IRF transcripts limiting downstream IFN-β production (6). Additional studies have independently verified these mechanisms and have progressed the analysis to demonstrate its functional relevance enhancing viral infections (7). More recently, studies have implicated a role for NSUN2 in regulating metabolism through observations of NSUN2 functionally stabilizes glycolytic transcripts (8, 9). The combination of metabolic and immune regulatory activities makes NSUN2 an intriguing target for treating cancer and viral infections. These signaling pathways also regulate biosynthetic processes; however, the role of NSUN2 in supporting bioproduction has yet to be explored.

In the current study, we have identified and validated a role for NSUN2 to promote antibody and viral particle production. By overexpressing NSUN2 in producer cell lines, we significantly improved antibody yields, including the immunotherapy agent pembrolizumab (anti-programmed death 1, PD-1), which retained its ability to neutralize the PD-1interaction with programmed death ligand 1 (PD-L1). Additionally, when cells were transfected to produce lentivirus, we found that NSUN2 promoted enhanced viral titers. Cells overexpressing NSUN2 were enriched for genes in the unfolded protein response (UPR) and protein secretion processes. Cell metabolism was also reprogrammed to protect cells against nutrient stress with fuel flexibility, ROS detoxification, and increased production and utilization of UDP-GlcNAc to modify secreted viral particles. These results place emphasis on the potential for NSUN2 in biomanufacturing systems to improve yields and reduced cost-to-product.

## RESULTS

### NSUN2 promotes antibody production

NSUN2 methylation activity stabilizes target transcripts and supports efficient protein translation via direct modification of tRNAs (10). The synthesis of large biologic molecules, such as antibodies, demand integrity and efficiency in the translation, folding, and secretion processes. To determine the association of NSUN2 with the production of antibodies, we first accessed transcriptomic data from a high productivity IgG1 producer cell line relative to its non-producing CHO-K1 GS KO-derived host (11). We found that NSUN2 was significantly enriched in the high IgG1-producing clone and a high EPO-Fc-producing clone (Figure 1A). To test if NSUN2 facilitated antibody production, we transduced ExpiCHO cells to stably overexpress NSUN2 (ExpiCHO-NSUN2), which was confirmed via western blot (Figure 1B) and transfected unmodified ExpiCHO and ExpiCHO-NSUN2 cells to secrete the immune therapy anti-PD-1 antibody, pembrolizumab. On Day 6 post-transfection, conditioned supernatants were collected, filtered, and antibody titers were measured with a Human IgG (H+L) microsphere assay. We found that ExpiCHO-NSUN2 cells provided a 5.8-fold increase in pembrolizumab production (Figure 1C). Similarly, we found 293FT-NSUN2 and transfected to produce pembrolizumab significantly improved yields by 2.3-fold (Figure S1A and S1B). Lastly, to confirm that the antibodies produced retained PD-1 neutralization activity we utilized a live cell-based PD-1/PD-L1 blockade assay, where interruption of PD-L1/PD-1 interaction activates the T cell receptor (TCR) resulting in luminescence. With this assay, we demonstrated that filtered supernatant collected from the parental and NSUN2-modified variants of, both, the HEK293FT and ExpiCHO cell lines containing unpurified pembrolizumab successfully neutralized PD-1, though less efficiently than commercial-grade purified pembrolizumab or nivolumab (Figure 1D). Collectively, these data indicate that NSUN2 activity is beneficial to the production of recombinant pembrolizumab and may have broader implications for manufacturing antibodies.

**Figure 1.**
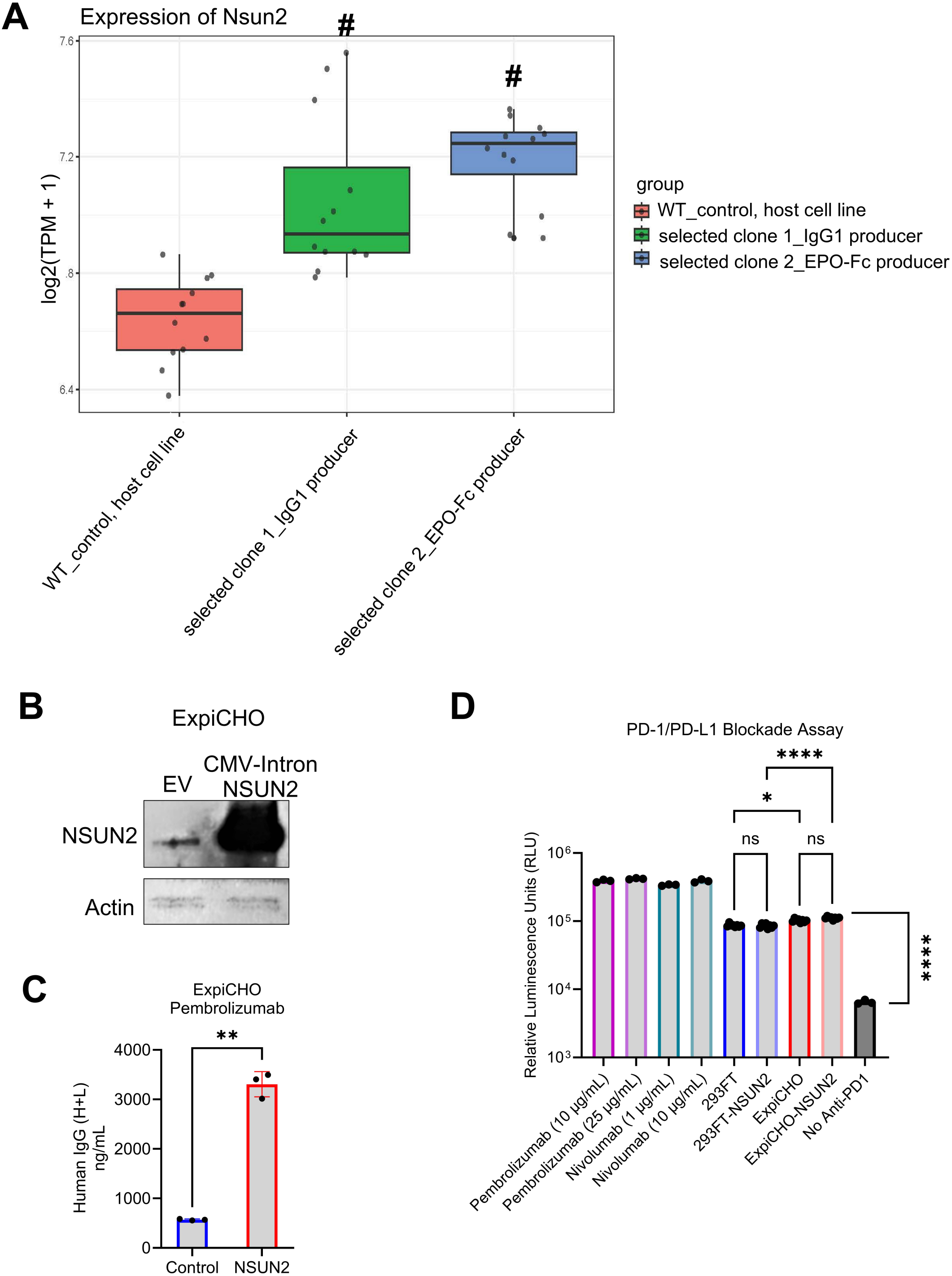
NSUN2 promotes antibody production. **(A)** Box plot depicting gene expression values as log_2_ (TPM+1) in WT-control host CHO cells, IgG1 producer clone, and EPO-Fc producer clone. # FDR < 0.001 **(B)** ExpiCHO cells were transduced with an empty vector or a construct to overexpress NSUN2. Expression was assessed via western blot detection of NSUN2 using β-Actin as a loading control. **(C)** Modified ExpiCHO cells were transiently transfected with a construct to express and secrete full-length pembrolizumab. Collected supernatants were diluted 10X and antibody titers were determined using a Human IgG (H+L) Microsphere Titer Assay. Bar graph depicts the mean concentration ± SD of Human IgG (ng/mL) from Control (n=3) and NSUN2 overexpressing cells (n=3). Welch’s t test was used to determine statistical significance (** p-value < 0.01). **(D)** PD-1 neutralization activity of pembrolizumab produced from ExpiCHO, ExpiCHO-NSUN2, 293FT, and 293FT-NSUN2 cells was assessed using a live-cell PD-1/PD-L1 blockade assay. For reference, commercial-grade pembrolizumab and nivolumab were included in the assay. Bar graph depicts the magnitude of PD-1/PD-L1 blockade as mean relative luminescence units (RLU) ± SD. Statistical significance was determined using an ordinary one-way ANOVA with Tukey’s multiple comparisons test (* p-value < 0.05, **** p-value < 0.0001).

### Overexpression of NSUN2 enhances lentivirus production

Previous studies have indicated a role for NSUN2 to regulate the innate immune response to active viral infections, sparking its development as a target for antiviral therapy (6). Considering the widespread use of viral vectors in research applications and biologic therapies, we hypothesized that NSUN2 activity would enhance viral vector production. To test this, we first stably overexpressed and empty vector (293FT) or NSUN2 in HEK293FT cells (293FT-NSUN2) and confirmed by western blot (Figure 2A). RNA-seq showed NSUN2 cells significantly enriched for genes in the unfolded protein response and protein secretion pathways (Figure 2B). Having already shown an enhanced ability to produce recombinant pembrolizumab, we next tested the effect of NSUN2 on lentivirus production by performing side-by-side transfections with 293FT and 293FT-NSUN2 cells. We found that NSUN2 overexpression provided a 48-fold increase in viral titers and the supernatants were 84-fold more effective at transducing target cells (Figure 2D), as determined by western blot and a fluorescent reporter of the target gene (Figure S1C and S1D). Together, these data demonstrate the utility of NSUN2 to support biomanufacturing processes that require efficient protein production and secretion.

**Figure 2.**
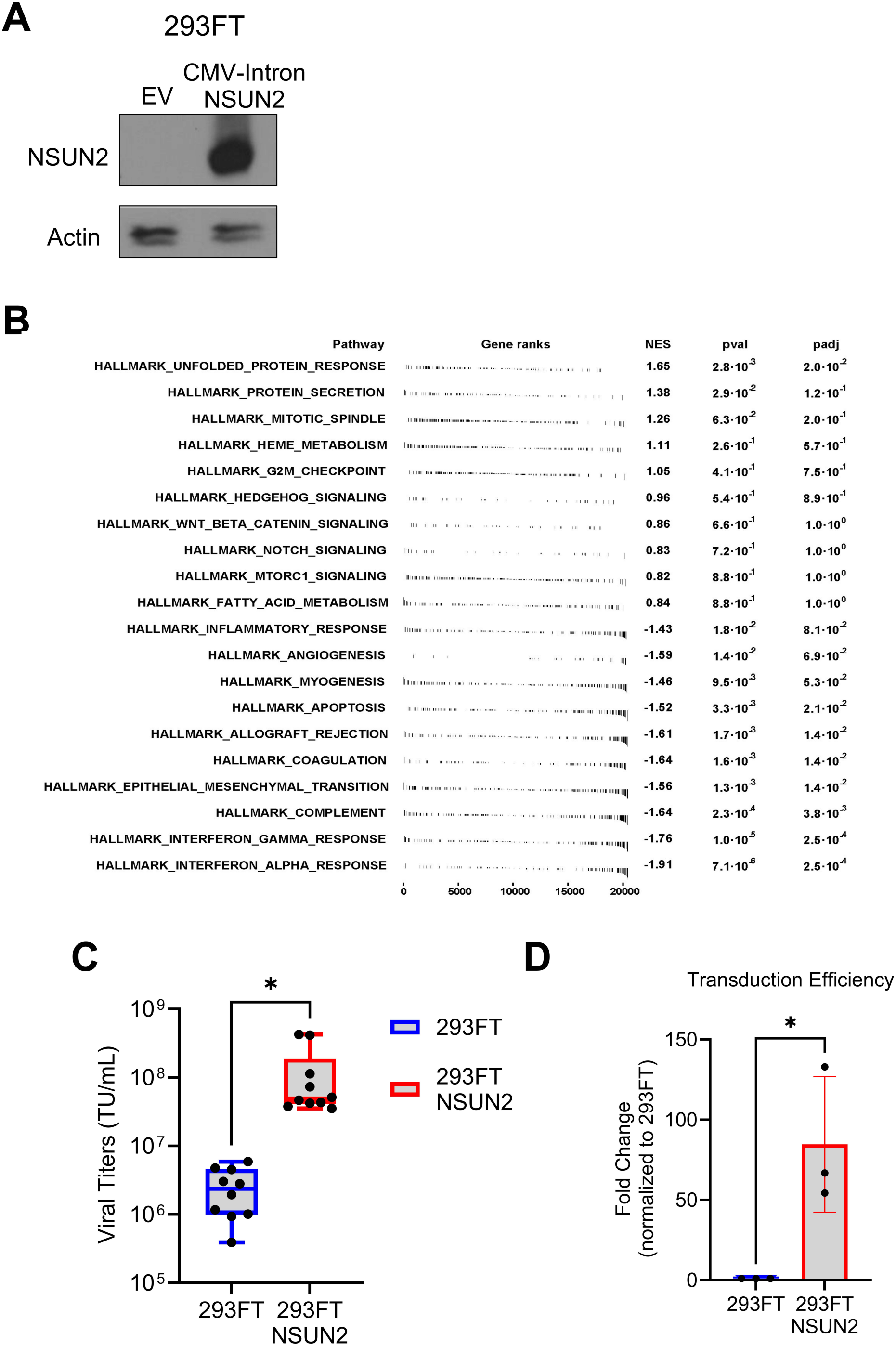
Overexpression of NSUN2 enhances lentivirus production. **(A)** HEK293FT cells were transduced with an empty vector or a construct to overexpress NSUN2. Expression was assessed via western blot detection of NSUN2 using β-Actin as a loading control. **(B)** Gene-set enrichment analysis was performed on RNA-seq data generated from 293FT and 293FT-NSUN2 cells. Table presents the top 10 enriched and depleted HALLMARK gene sets. **(C)** 293FT and 293FT-NSUN2 cells were transfected to generate lentivirus particles, which were collected and purified 48 hours post-transfection. Viral titers were determined with a rapid lateral flow assay that detects the presence of p24 and transduction units were computed by comparing to a control sample with known titer. Box plot depicts biologically-independent data points of mean viral titers (TU/mL) ± SD. Statistical significance was determined using an unpaired Lognormal t test with Welch’s correction (* p-value < 0.05). **(D)** Randomized lentiviral supernatants were used to transduce the 786-O cell line to drive expression of a target gene (ACSS2) with an mCherry reporter. Transduction efficiency was determined using ImageJ analysis of the fluorescent reporter. Bar graph depicts fold change of the fluorescent signal normalized to the 293FT samples. Statistical significance was determined using an unpaired t test (* p-value < 0.05).

### NSUN2 directs metabolic reprogramming to support bioproduction

Biosynthetic processes are metabolically demanding and require nutrient consumption and energy expenditure (12). We therefore sought to assess how NSUN2 regulates cell intrinsic metabolic activity and characterize the impact of those changes on bioproduction. First, we compared glucose consumption by measuring the concentration of glucose in growth medium over time. Intriguingly, glucose was significantly depleted in the medium from 293FT-NSUN2 cells that had been transfected to generate lentivirus (Figure 3A, left). This result was validated with an independent targeted metabolomics analysis (Figure 3A, right).

**Figure 3.**
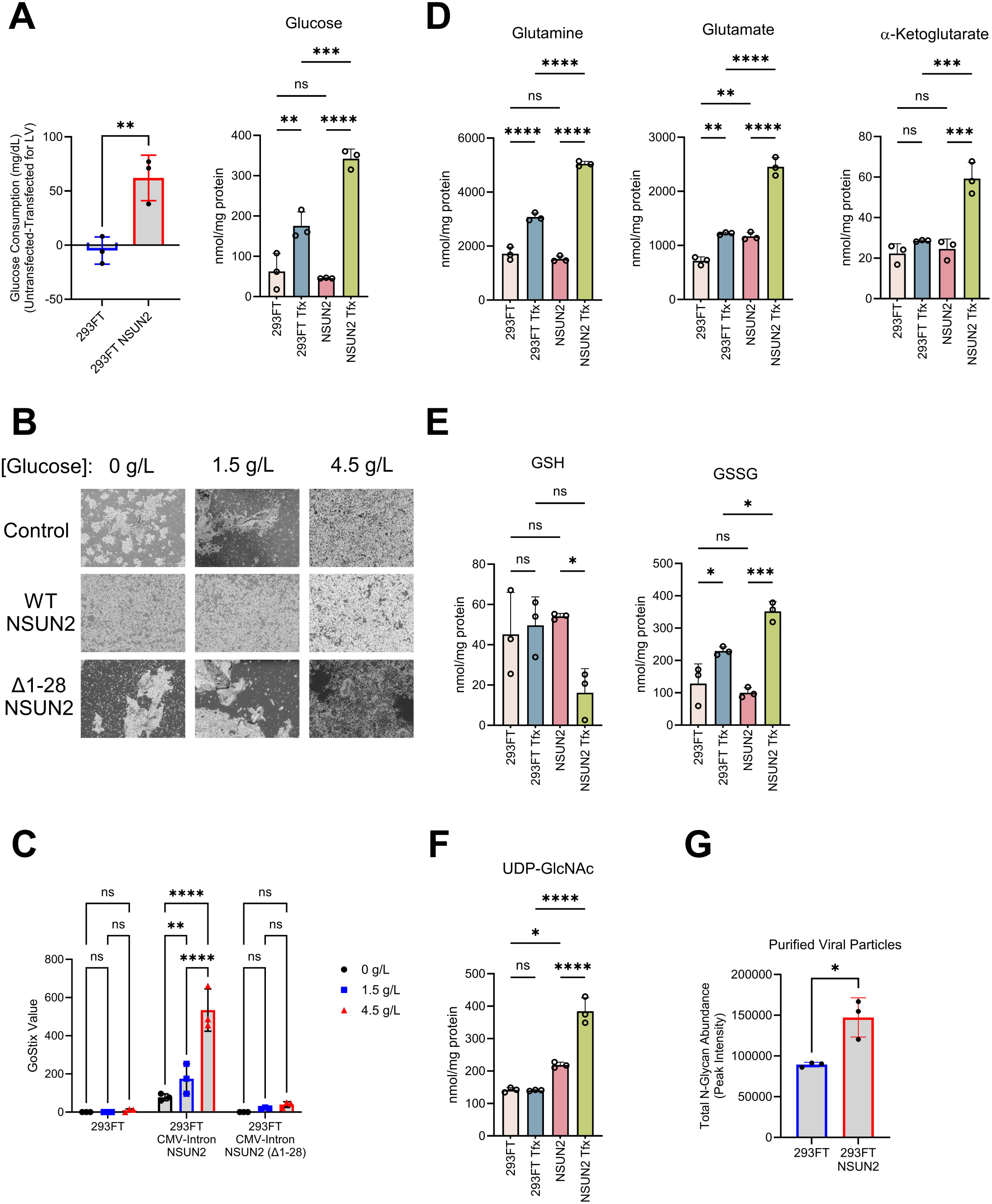
NSUN2 directs metabolic reprogramming to support bioproduction. **(A)** Bar graph (left) depicts glucose consumption (mg/dL) as mean ± SD, calculated by subtracting concentrations during virus production from concentrations under normal growth conditions. Statistical significance was determined with an unpaired t test (** p-value < 0.01). Bar graph (right) depicts as mean ± SD glucose abundance (nmol/mg protein) measured via LC-MS/MS. Statistical significance was determined using an ordinary one-way ANOVA and Tukey’s multiple comparisons test (** p-value < 0.01, **** p-value < 0.0001). **(B)** Representative phase-contrast images at 4X magnification of 293FT,293FT-NSUN2, and 293FT-NSUN2 (Δ1-28) cells transfected to make virus and cultured in growth media containing 0, 1.5, or 4.5 g/L glucose. **(C)** Viral particles were purified from the cells in (B) and titers were measured with the rapid lateral flow p24 assay. Data are presented as mean ± SD of the GoStix Value. Statistical significance was determined using a two-way ANOVA with Tukey’s multiple comparisons test (** p-value < 0.01, **** p-value < 0.0001). **(D-F)** Metabolite abundance was measured via LC-MS/MS in 293FT and 293FT-NSUN2 cells in normal growth conditions and 48 hours post-transfection for lentivirus production. Bar graphs depict mean ± SD abundance of the metabolites. Statistical significance was determined using an ordinary one-way ANOVA and Tukey’s multiple comparisons test (* p-value < 0.05, ** p-value < 0.01, *** p-value < 0.001, **** p-value < 0.0001). **(G)** Viral particles were purified from the cells used in the metabolomics analysis and N-Glycan profiling was performed with mass spectrometry. Bar graph shows the total N-Glycan abundance determined by peak intensity as mean ± SD. Statistical significance was determined using an unpaired t test (* p-value < 0.05).

NSUN2 has a domain comprised of amino acids 1-28 that is reported to bind directly to glucose and regulates methyltransferase activity (5). Thus, we hypothesized that the glucose-binding domain was required for NSUN2-mediated bioproduction. To test this, we stably transduced 293FT cells with a truncated mutant (293FT-NSUN2 Δ1-28), cultured the 293FT, 293FT-NSUN2, and 293FT-NSUN2 (Δ1-28) cells in growth medium containing 0 g/L, 1.5 g/L, or 4.5 g/L growth medium, and transfected them to produce lentivirus. Remarkably, the 293FT-NSUN2 cells remained viable in the absence of glucose and retained the ability to produce virus, whereas cells expressing the Δ1-28 NSUN2 mutant were unable to grow under glucose deprivation and no longer displayed enhanced lentiviral production when cultured with high glucose concentrations (Figure 3B and 3C). These data demonstrate that the glucose-binding domain is critical to support lentiviral production and suggests that the glucose-binding domain may have a role in metabolic plasticity.

To better understand the role of NSUN2 in reprogramming metabolism, we performed targeted metabolomics on 293FT and 293FT-NSUN2 cells in standard culture and transfected to make lentivirus (Figure S2). This metabolic profiling revealed a significant increase in the abundance of glutamine, glutamate, and α-ketoglutarate in 293FT-NSUN2 cells transfected to make lentivirus and a significant increase in glutamate in the 293FT-NSUN2 cells at baseline (Figure 3D). Intriguingly, the virus-producing 293FT-NSUN2 cells exhibit significant depletion of reduced glutathione (GSH) coupled with a significant increase in oxidized glutathione (GSSG) indicative of a active ROS neutralization (Figure 3E), a feature that was only observed in the 293FT-NSUN2 cells transfected to make lentivirus. These data indicate that NSUN2 activity may support a shift to glutaminolysis as a source of fuel and glutathione to maintain low oxidative stress.

The hexosamine biosynthetic pathway is a shunt from glycolysis and incorporates many metabolic inputs, including glucose and glutamine, to produce the UDP-GlcNAc sugar moiety. UDP-GlcNAc is a substrate for O- and N-linked glycosylation of target proteins and this post-translational modification can alter the stability, trafficking and secretion, and function of its targets (13). Metabolomic analysis also showed a significant increase in UDP-GlcNAc in 293FT-NSUN2 cells at baseline, which nearly doubled during virus production (Figure 3F). Next, we hypothesized that elevated UDP-GlcNAc resulting from NSUN2-mediated metabolic reprogramming was utilized by the cells to modify secreted products. To test this, we purified the viral particles produced from the cells used in the metabolomics analysis and performed N-Glycan Profiling proteomic analysis. Here, we observed a significant increase in the abundance of N-Glycans decorating viral particles produced from 293FT-NSUN2 cells (Figure 3G). Collectively, these results highlight a novel role for NSUN2 reprogramming metabolism to functionally support bioproduction.

## DISCUSSION

NSUN2 is a well-characterized RNA methyltransferase that post-transcriptionally adds 5-methylcytosine modifications to mRNAs and tRNAs, conferring stability and supporting protein translation (14, 15). Notably, the target repertoire of NSUN2 includes transcripts involved in the regulation of type I interferon responses (6, 7), antioxidant responses (16), and transcripts encoding genes in glycolysis and other metabolic processes (2, 5, 8, 9). Production of biological therapeutic molecules such as antibodies and viral vectors is energy intensive, and the processes typically invoke cellular stress responses (17, 18). Many strategies have been developed to enhance this process, including growth medium optimization, pharmacologic interventions, and genetically modifying producer cells. While many of these approaches have been successful, additional improvements are necessary to improve accessibility and affordability of immunotherapies, gene therapies, and cell therapies. In the present study, we performed an unbiased analysis of a publicly available data set and validated that NSUN2 is upregulated in highly productive CHO cell clones. Suggestive of a role supporting antibody production, we sought to directly interrogate the involvement of NSUN2 in bioproduction.

Using stable overexpression of NSUN2 in ExpiCHO and HEK293FT cell lines, we showed that NSUN2 activity promoted antibody and lentiviral particle production. Mechanistically, these effects were driven by intrinsic reprogramming of the transcriptome and metabolome to support biosynthetic processes and protein secretion. Notably, NSUN2-mediated metabolic reprogramming shielded cells from nutrient deprivation and enhanced UDP-GlcNAc abundance to viral particle glycosylation. Given these results, it is intriguing to consider how co-expressing NSUN2 in CAR-T cells might benefit these therapies as they traverse the harsh tumor microenvironment.

Glucose, when metabolized, provides energy to cells and yields valuable biosynthetic precursors. NSUN2 carries a glucose-binding domain that supports its methyltransferase activity. Indeed, our data demonstrate a direct link between glucose concentrations and NSUN2-enhanced viral titers. Further, our data demonstrate that the glucose-binding domain is required for protection from nutrient stress and optimal viral particle yields. Future studies will be aimed at testing whether the glucose-binding domain can bind to other molecules and alter NSUN2 activity in the absence of glucose. Additionally, we intend to perform heavy isotope labeling to detail how NSUN2 directs glucose and glutamine metabolism in various conditions, as we observed a significant increase in glutamine, glutamate, and α-ketoglutarate when cells overexpressing NSUN2 were producing virus.

Nrf2 is a gateway to the antioxidant response aimed at detoxifying ROS and preventing cell damage. NSUN2 methylates Nrf2 mRNA, stabilizing the transcript and increasing Nrf2 protein expression (16). Interestingly, we found that cells overexpressing NSUN2 accumulated reduced glutathione during production of lentiviral particles. These findings indicate that cells with higher NSUN2 expression have an enhanced propensity to mitigate the effects of ROS accumulation. Considering these findings, future studies will explore the NSUN2-Nrf2 relationship as it pertains to evading nutrient stress and supporting bioproduction. Moving forward, these studies will provide a strategy to bring the benefits of NSUN2 overexpression to commercially scaled and optimized workflows with the goal of reducing the costs of biological therapies.

## EXPERIMENTAL PROCEDURES

### Cell Culture

HEK293FT and ExpiCHO cell lines were purchased from Thermo Fisher Scientific. HEK293FT cells were cultured using Gibco Dulbecco’s Modified Eagle Medium (DMEM) supplemented with 10% fetal bovine serum (FBS), 1% L-glutamine, and 10 mL/L penicillin/streptomycin (Sigma). HEK293FT cells were maintained at 37°C in a 5% CO2 incubator. The ExpiCHO cell line was cultured following the provider’s suggested protocol. Briefly, upon receipt ExpiCHO cells were thawed and transferred directly into a 125-mL polycarbonate, disposable, sterile, vent-cap Erlenmeyer shaker flask containing 30 mL of pre-warmed ExpiCHO™ Expression Medium. The ExpiCHO cells were incubated in a 37°C incubator with ≥80% relative humidity and 8% CO2 on a 19mm diameter orbital shaker platform set to 125 ± 5 rpm. 3 days after thaw, cell density and viability were regularly monitored using Trypan Blue staining and a TC20 cell counter (BioRad) and cells were subcultured once the culture has reached 4 × 10^6^–6 × 10^6^ viable cells/mL.

### Lentivirus Production and Transduction

293FT cells and 293FT-NSUN2 cells were used for packaging the vectors into lentivirus. The cells were allowed to reach 70% confluency and on the day of transfection, 1 hour prior to transfection growth media was replaced with Optimem. For each plate, a transfection cocktail was prepared using 20 µg of the experimental plasmid, 15 µg PAX2, 6.5 µg of pMD2.G, 62 µl of CaCl_2_, and sterile dH_2_O to bring the total volume to 500 µl, then 500 µl of 2X HBS was added and mixed by pipetting. The transfection media was then added to the 293FT and 293FT-NSUN2 cells, gently swirled, and incubated for 5-7 hours at 37°C. Transfection medium was then discarded and replaced with 10-12 mL of fresh growth media and the cells were allowed to produce viral particles for 48-72 hours. The lentiviral supernatants were then collected and passed through a 0.45 micron filter to be used immediately or stored at -80°C for later use.

Lentiviral transduction of HEK293FT and ExpiCHO cells was performed by adding 1 mL of purified lentivirus mixed with 10 μL of 10 mg/mL polybrene to the cultures and incubating for 24 hours at 37°C. The next day, transduction media was replaced with fresh growth media and cells were returned to 37°C incubator for another 24 hours. On the following day, the media of the transduced cells was supplemented with the antibiotic corresponding to the selectable antibiotic resistance marker in each plasmid for 24 hours, and the resistant clones were expanded for experimental use.

### Recombinant Pembrolizumab Production

For transient expression modifications, ExpiCHO cells were transfected following the manufacturer’s standard protocol for transfection. Briefly, 3 × 10^6^–4 × 10^6^ cells/mL with viability > 90% were seeded into a 125-mL polycarbonate, disposable, sterile, vent-cap Erlenmeyer shaker flask containing 30 mL of pre-warmed ExpiCHO™ Expression Medium and allowed to grow overnight. On the next day (Day 0), viability (95–99% to proceed with transfection) and density (7 × 10^6^–10 × 10^6^ viable cells/mL) were measured and cultures were diluted to 6 × 10^6^ viable cells/mL with fresh, pre-warmed ExpiCHO™ Expression Medium. ExpiFectamine™ CHO/plasmid DNA complexes were prepared using cold reagents (4°C). 0.5–1.0 µg per mL of culture volume of total DNA plasmid was diluted in 1mL of cold OptiPRO medium, followed by the addition of 80 µL of ExpiFectamine CHO Reagent. The DNA-transfection reagent solution was mixed by gentle inversion and incubated at room temperature for 5 minutes, then slowly transferred to the shaker flask containing ExpiCHO cells and incubated overnight. The following day, 150 µL of ExpiCHO Enhancer and 6 mL of ExpiCHO Feed were added directly to the flasks and the transfection cultures were then returned to the 37°C incubator with a humidified atmosphere of 8% CO2 with shaking. Conditioned supernatants were harvested at 6-10 days post-transfection by centrifugation 1,500 rpm x 5 minutes at 4°C, passed through a 0.45 micron filter, and transferred to fresh collection tubes for storage and functional analysis.

293FT and 293FT-NSUN2 cells were transfected using LipoFectamine 3000 following the manufacturer’s protocol. Briefly, on the day prior to transfection, 293FT and 293FT-NSUN2 cells were split and plated to be ∼80% confluent at the time of transfection. On the following day, the transfection solutions were prepared by diluting 12.5 μL of LipoFectamine 3000 in 500 μL of Opti-MEM in a conical tube and 20 μg of DNA and 80 μL of P3000 Reagent in 500 μL of Opti-MEM in a separate conical tube. Each of the tubes were vortexed for 2-3 seconds and then the DNA-P3000 solution was added to the LipoFectamine tube for a 15 minute incubation at room temperature. Following the incubation, the DNA-lipid complexes were added dropwise directly to the growth media of the cells and returned to 37°C incubator. Samples were collected at different time points to determine successful transfection and to perform downstream analysis.

### Western Blot

Cells were harvested and suspended in RIPA buffer supplemented with 1x Halt protease inhibitor cocktail (Thermo Fisher Scientific) and subjected to mechanical needle lysing with a 25G needle (BD) while being kept on ice. Cell lysates were pelleted via centrifugation at 14,000 x g for 5 minutes at 4°C and supernatants were transferred to fresh Eppendorf tubes for immediate analysis via SDS-PAGE or preservation at -20°C. Protein concentrations were determined using the BCA protein quantification method. For SDS-PAGE analysis, 50 µg of protein per sample were denatured by boiling at 95°C for 5 minutes and then loaded into and run on a 4-20% gradient polyacrylamide gel (BioRad), followed by transfer onto a PVDF membrane. The membranes were then subjected to immunoblotting with NSUN2 and β-Actin primary antibodies. For immunoblotting analysis of pembrolizumab, 50 µg of whole cell lysate extracts and clarified conditioned supernatants were loaded directly into 4-20% gradient polyacrylamide gel (BioRad), followed by transfer onto a PVDF membrane. The membranes were then subjected to direct detection of IgG using an HRP-conjugated anti-Human IgG (H+L) secondary antibody (Thermo Fisher Scientific, Cat# 31410) and ECL substrates.

### Human IgG (H+L) ELISA

Conditioned supernatants from 293FT and 293FT-NSUN2 cells were clarified of cellular debris via centrifugation, passed through a 0.45 micron filter, and titered using the Human IgG ELISA Kit (abcam, Cat# ab195215) following the manufacturer’s protocol. Briefly, the cell culture supernatants were centrifuged at 2,000 x g for 10 minutes to remove debris and transferrer to fresh collection tubes. Prior to beginning the assay, all reagents and working standards were prepared per the manufacturer’s instructions. Once equilibrated to room temperature, 50 μL of samples and standards were loaded into the appropriate wells followed by the addition of 50 μL of the Antibody Cocktail to each well. The loaded plate was then sealed and incubated at room temperature for 1 hour in a plate shaker set to 400 rpm. Following the incubation, each well was washed 3 x 350 μL 1X Wash Buffer PT. After the last wash, all excess liquid was removed and then 100 μL of TMB Development Solution was added to each well and incubated for 10 minutes at 400 rpm in the dark. The reaction was halted by adding 100 μL of Stop Solution to each well and mixed with a plate shaker for 1 minute followed by sample measurement at 450nm and concentration determination by plotting against the standard curve.

### Human IgG (H+L) Microsphere Titer Assay

Conditioned supernatants from ExpiCHO and ExpiCHO-NSUN2 cells were clarified of cellular debris via centrifugation, passed through a 0.45 micron filter, and titered using the Easy-Titer Human IgG (H+L) Assay Kit (Thermo Fisher Scientific, Cat# 23310) following the manufacturer’s protocol. Briefly, a BCA assay was used to determine the protein concentrations for each sample and then 100 ng/mL of each sample was used for the assay. To prepare the assay, 20 μL of the anti-IgG sensitized bead suspension was pipetted into each well, followed by 20 μL of the standards (5 to 500 ng/mL) or the experimental samples. Once loaded, the 96-well microplate was incubated at room temperature for 5 minutes with vigorous mixing. The samples were then incubated with 100 μL of Kit Blocking Reagent for 5 minutes with vigorous mixing. After blocking, absorbance was measured on a standard plate reader at 340nm and concentrations were computed from the standard curve.

### Viral Titer Quantification

Purified viral supernatants were titered using Lenti-X GoStix (Takara Bio) following the procedure outlined by the manufacturer. Briefly, a control lentivirus stock (VectorBuilder) with a known titer is first analyzed to provide a baseline for the test, followed by the experimental samples. To perform the assay, 20 μl of viral supernatant is transferred via pipette to the GoStix cassette followed by 80 μl of chase buffer, allowing the samples to flow through the cassette. After 10 minutes, a control band and a test band that detects lentiviral p24 will appear and the assay is imaged using the Lenti-X GoStix application, which provides a quantitative value based on band intensity. For experimental samples, multiple dilutions were tested to ensure a test falling within the detectable range of the assay. Following sample reading, the GoStix value was converted to transduction units per mL (TU/mL) of virus based on the control virus test.

### PD-1/PD-L1 Blockade Assay

The PD-1/PD-L1 Blockade Bioassay (Promega, cat# J1250) is a live cell-based bioluminescent assay where two genetically engineered cell lines, PD-1 effector cells and PD-L1 aAPC/CHO-K1 cells, are cultured together to block the PD-L1 and PD-1 interaction which inhibits T cell receptor (TCR) activation. When PD-1 or PD-L1 blocking mAbs are added into the co-culture system, PD-L1/PD-1 interaction is impaired and the TCR is activated which can be detected by adding Bio-Glo™ Reagent. The assay was performed in a 96-well plate format following the manufacturer’s instructions. Briefly, PD-L1 aAPC/CHO-K1 cells were cultured in Ham’s F12 media containing 10% FBS in a white, flat bottom 96-well plate and incubated overnight in a 37 °C incubator with 5% CO2. The next day, the supernatant was replaced with assay buffer (RPMI with 1% FBS) and several dilutions of commercial-grade Pembrolizumab and Nivolumab, as well as filtered supernatant containing unpurified Pembrolizumab produced using 293FT, 293FT-NSUN2, ExpiCHO, and ExpiCHO-NSUN2 were added into the plates containing the PD-L1 aAPC/CHO-K1 cells. The PD-1 effector cells were then thawed in RPMI media containing 1% FBS, added to the plates, and incubated at 37 °C incubator with 5% CO2 for 24 hours. The next day, Bio-Glo™ Reagent was added into the plates and luminescence was measured using a Promega Glomax plate reader generating a relative luminescence units (RLU) readout per sample.

### RNA-seq

293FT cells were transduced to stably express an empty vector control or overexpress NSUN2. Following antibiotic selection, the 293FT and 293FT-NSUN2 cells were plated and cultured in standard growth media (DMEM, 10% FBS, 1% L-Glutamine, 1% Pen/Strep) for 48 hours. RNA was extracted from biological triplicates of each condition and a quality control analysis was performed. The samples were then subjected to mRNA enrichment and cDNA library preparation utilizing the stranded mRNA (polyA-selected) library preparation kit. Sequencing was performed at Paired-End 150 bp on the Illumina NovaSeq X Plus targeting an average of 30M reads per sample. The fastq files containing raw reads were first trimmed using fastp (version 0.23.4). Then the trimmed reads were aligned to the human genome (GRCh38.primary, version 45) using STAR (version 2.7.3a) before quantifying gene expression using featureCounts against the respective annotations from gencode (https://www.gencodegenes.org/). The differentially expressed genes were defined as adjusted p-value < 0.05 and logFC > 1 with edgeR (version 3.42.4). The GSEA analysis was performed with the R package ’fgsea’ (version 1.26.0) using the ranked gene list by log-transformed fold change of gene expression. The CHO RNA-seq dataset was downloaded from GEO (GSE217637) and quantified with salmon (version 1.10.3) to get the TPM values to make the box plot.

### Targeted Metabolomics

293FT and 293FT-NSUN2 cells were cultured in growth media or transfected to make lentivirus (Tfx) for 48 hours. The cells were then pelleted in 15 mL conical tubes and gently washed with room temperature PBS. After washing, cells were pelleted, PBS was removed, samples were flash frozen in liquid N_2_ and stored in a -80°C freezer until ready for metabolite extraction. 2 mL of -80°C 80:20 MeOH:H_2_O was added to the cells and vortexed vigorously. Then, 100 nmol of internal standard (^13^C-1-Lactate, MilliporeSigma, Burlington, MA) was spiked into each sample. Cells were then placed in -80°C freezer to extract overnight. After extraction, precipitated protein from extracted cells was pelleted at 2,800 x *g* for 10 minutes at 4°C. The supernatant containing extracted metabolites was then transferred to a new 15 mL conical tube. Extracts were then dried under N_2_. Precipitated protein pellets were resolubilized and protein concentration was measured via BCA assay (Thermo Fisher Scientific, Waltham, MA). Dried samples were resuspended in 80 µL 3:2 mobile buffer A: mobile buffer B (see below) and transferred to 1.7 mL Eppendorf tubes. Samples were then centrifuged at 16,000 x *g* for 10 minutes at 4°C to remove any insoluble debris. 18 µL of the sample was then chromatographed with a Shimadzu LC system equipped with a 100 x 2.1mm, 3.5μm particle diameter XBridge Amide column (Waters, Milford, MA). Mobile phase A: 20 mM NH_4_OAc, 20 mM NH_4_OH, 5% acetonitrile in H_2_O, pH 9.45 (pH with NH_4_OH); mobile phase B: 100% acetonitrile. With a flow rate of 0.45 mL/min the following gradient was used: 2.0 min, 95% B; 3.0 min, 85% B; 5.0 min, 85% B; 6.0 min, 80% B; 8.0 min, 80% B; 9.0 min, 75% B; 10 min, 75% B; 11 min, 70% B; 12 min, 70% B; 13 min, 50% B; 15 min, 50% B; 16 min 0% B; 17.5 min, 0% B; 18 min, 95% B. The column was equilibrated for 3 minutes at 95% B between each sample. Scheduled MRM was conducted in negative mode with a detection window of 120 seconds using an AB SCIEX 6500 QTRAP with the analyte parameters below. All analytes were quantified via LC-MS/MS using the ^13^C-1-Lactate internal standard and normalized to the protein in each respective sample’s cell pellet. Outliers were removed using interquartile range.

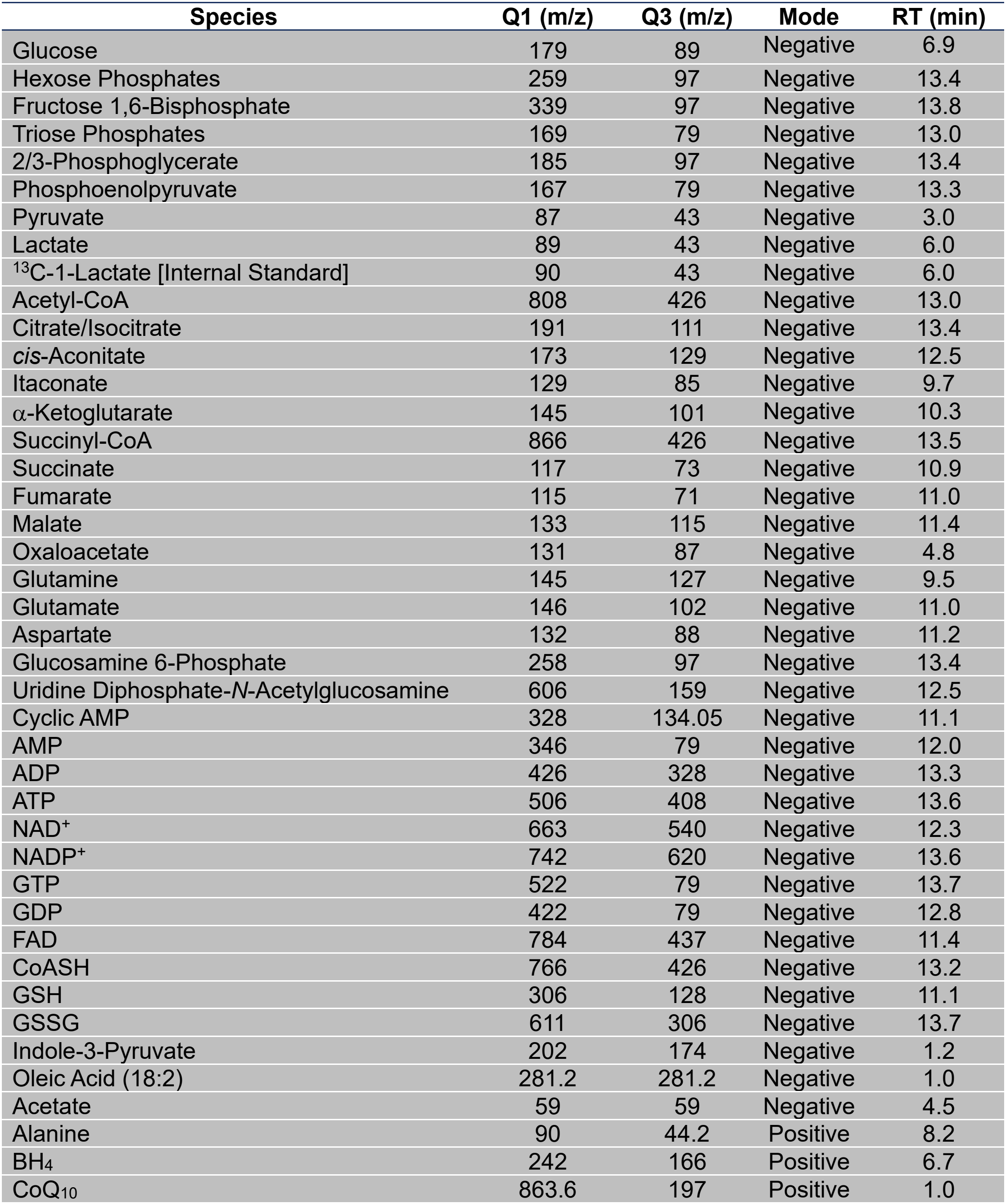

### Glycosylation Proteomics

293FT and 293FT-NSUN cells were transfected to generate lentivirus for an empty vector construct. Viral particles were purified by passing lentiviral supernatants through a 0.45 μm filter into a 50 mL conical tube. The purified viral particles were then concentrated using the Lenti-X Concentrator (Takara Bio) as described by the manufacturer. Briefly, one volume of clarified viral supernatant is combined with three volumes of the Lenti-X Concentrator reagent and mixed with gentle inversion. The combined mixture is then incubated at 4°C for 30 minutes. Following incubation, the samples are centrifuged at 1,500 x g for 45 minutes at 4°C, allowing the particles to precipitate into a visible pellet. The residual supernatant was carefully removed and the pellets containing purified, concentrated viral particles were flash frozen to prepare for shipment to Creative Proteomics for N-Glycosylation analysis.

### Reagents & Supplies

Glassware and glass tubes are cleaned with Milli Q water and dried beforehand. Reagents are weighted on aluminum foils with utensils cleaned with Milli Q water beforehand. Whenever possible, liquid reagents are handled with disposable glass pipettes. Solvents are HPLC grade or higher.

### N-glycans preparation

Samples were washed with PBS and resuspended in an SDS lysis buffer and homogenized by pipetting and probe sonication. Samples were reduced with 10 mM DTT at 100°C for 10 mins. Samples were desalted and resuspended in 50 mM ammonium bicarbonate with 1 μL of PNGase F, and then incubated at 37°C overnight. 4. N-glycans were separated from O-glycoprotein and purified by Hypercarb column. Lyophilize the sample.

### MS analysis

Samples were run on a Thermo Fisher Orbitrap Fusion Lumos Mass Spectrometer in negative ion mode. Data analysis was done using Thermo Fisher Freestyle software and GlycoWorkBench.

### Quantification and Statistical Analysis

All statistical analyses were performed using GraphPad Prism 6 following the suggested test parameters. In the determination of statistical significance, a minimum of three independent experiments were performed and a p-value of less than 0.05 was set as the threshold. All data are represented as mean ± SD.

## DATA AVAILABILITY

The RNA-seq dataset has been deposited onto the Gene Expression Omnibus repository and made publicly accessible (GSE299755).

## CONFLICT OF INTEREST

Z.A.B. has filed a patent application, PCT/US25/27883.

X.Y. has no conflicts to report.

E.Q.J. has no conflicts to report.

A.P.J. has no conflicts to report.

W.K.R. has filed a patent application, PCT/US25/27883.

J.C.R. was a member of the Scientific Advisory Board for Sitryx Therapeutics.

## ACKNOWLEDGEMENT

The authors would like to give a special thanks to the Vanderbilt Technologies for Advanced Genomics core facility for their services assisting with RNA sequencing experiments. The authors would also like to acknowledge the efforts of Creative Proteomics for their services providing the N-Glycosylation proteomic analysis.

## AUTHOR CONTRIBUTIONS

Z.A.B. conceptualized the project, performed all the cell culture experimental procedures, generated and analyzed viral supernatants and pembrolizumab preparations, performed all western blots, ELISAs, and microscopy for provided images, performed formal analysis, and authored and edited manuscript.

X.Y. performed all transcriptomic analysis and contributed to authoring and editing the manuscript.

E.Q.J. performed all metabolomic sample preparation and analysis, including data analysis and visualization, and contributed to authoring and editing the manuscript.

A.P.J. reviewed data, and contributed to authoring and editing the manuscript.

W.K.R. conceptualized the project, provided funding support, reviewed data, and contributed to authoring and editing the manuscript.

J.C.R. conceptualized the project, provided funding support, reviewed data, and contributed to authoring and editing the manuscript.

## FUNDING AND ADDITIONAL INFORMATION

This study was supported by funding from the National Institutes of Health R01DK105550 (J.C.R.) and R01CA217987 (J.C.R.). Additionally, this project would not be made possible without the support of the Vanderbilt Center for Immunobiology. The content is solely the responsibility of the authors and does not necessarily represent the official views of the National Institutes of Health.

## ABBREVIATIONS

5-methylcytosine (m^5^C), chinese hamster ovarian (CHO), Dulbecco’s modified eagle medium (DMEM), empty vector (EV), fetal bovine serum (FBS), glutamine synthetase (GS), interferon (IFN), NOL1/NOP2/Sun domain family member 2 (NSUN2), programmed death 1 (PD-1), programmed death ligand 1 (PD-L1), reactive oxygen species (ROS), T cell receptor (TCR).

---

**Figure S1.**
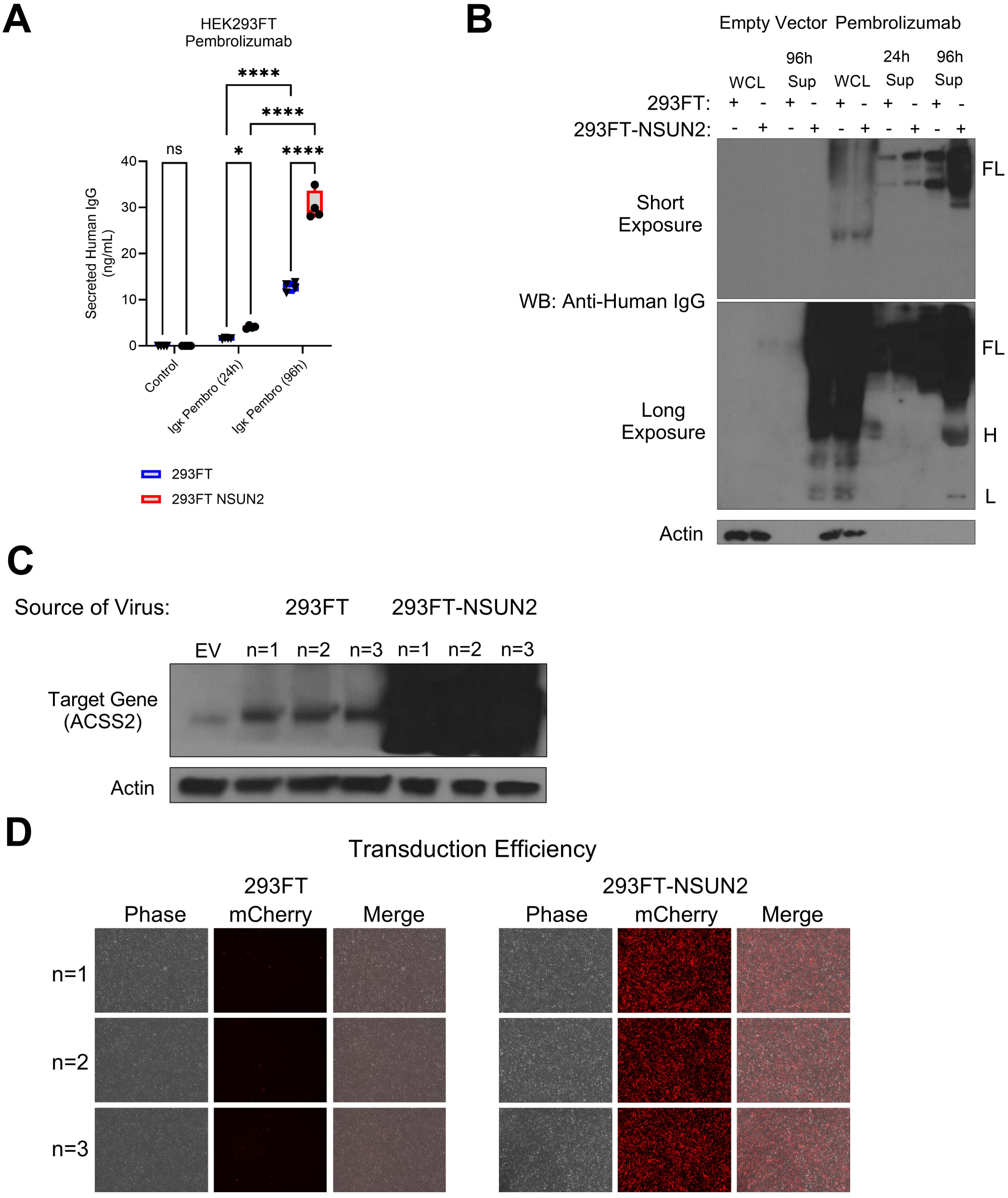
(A) Modified HEK293FT cells were transiently transfected with a construct to express and secrete full-length pembrolizumab. Supernatants were collected at 24 and 96 hours and antibody titers were determined using a Human IgG (H+L) ELISA. Bar graph depicts the mean concentration ± SD of Human IgG (ng/mL) from Control (n=4) and NSUN2 overexpressing cells (n=4). Two-way ANOVA with Tukey’s multiple comparisons test was used to determine statistical significance (**** p-value < 0.0001). (**B**) Western blotting with anti-Human IgG was used to detect effective transfection of pembrolizumab construct and subsequent secretion of the antibody into the supernatant at 24 and 96 hours. β-Actin was used as a loading control. (**C**) 786-O cells were transduced with virus produced from HEK293FT Control and HEK293FT-NSUN2 cells to drive overexpression of ACSS2. Western blot image shows biological triplicate for each condition comparing transduction efficiency via detection of ACSS2. β-Actin was used as a loading control. (**D**) Transduced cells from (**C**) were viewed with a Keyence microscope capturing images from the phase-contrast and mCherry channels, then overlaying the images. mCherry images were used for quantification with ImageJ.

**Figure S2.**
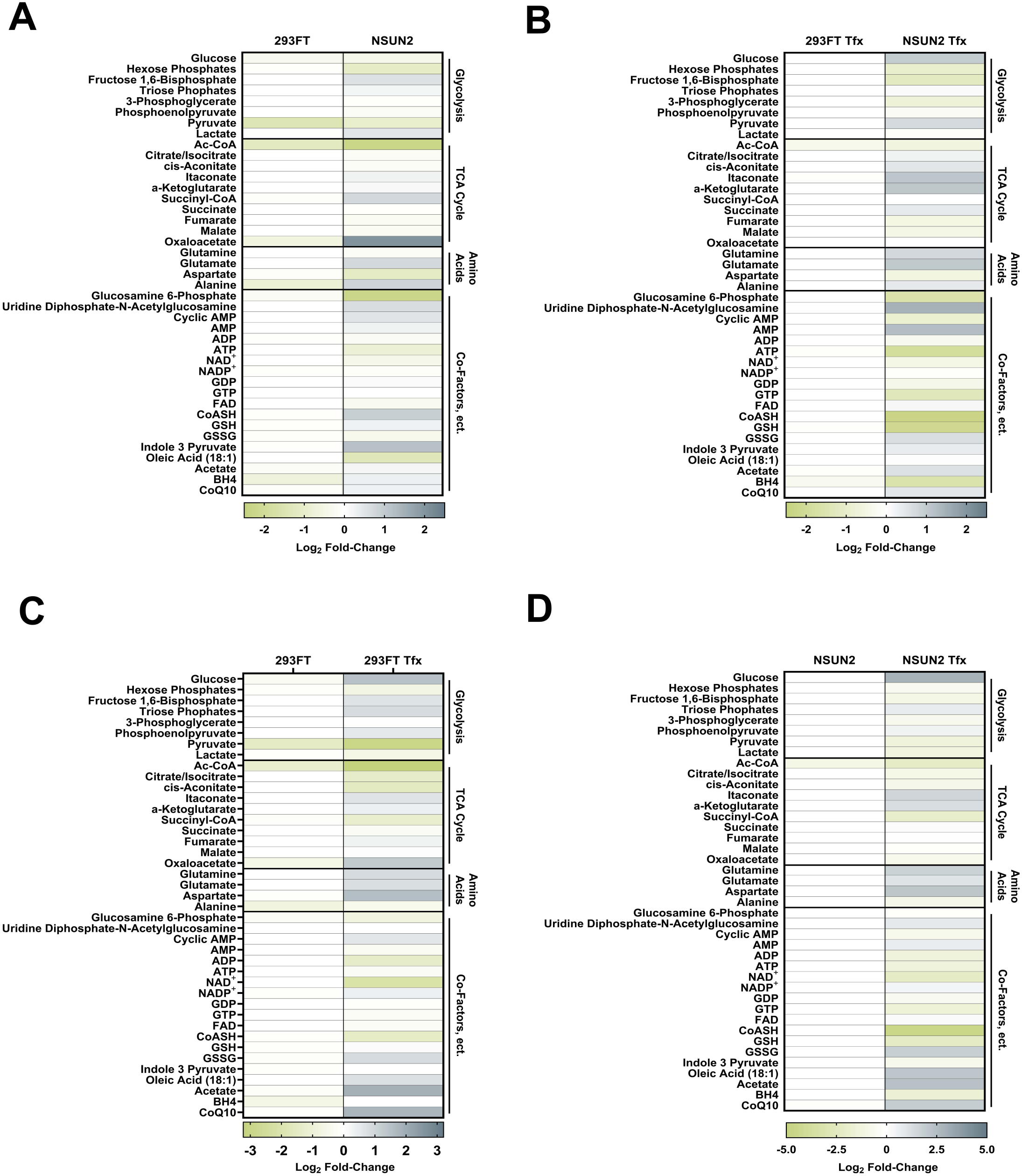
(A-D) Targeted metabolomics analysis was performed on HEK293FT and HEK293FT-NSUN2 cells in normal growth conditions and 48 hours post-transfection. Heatmaps depict Log2 Fold-Change (blue = positive, green = negative) of the metabolites for each comparison.

